# The mountains are calling, can I go? Developmental plasticity may alleviate hypoxia during the elevational range shifts of lowland odonates

**DOI:** 10.64898/2026.12.15.774168

**Authors:** Martha R. Young, Michael P. Moore

**Affiliations:** Department of Integrative Biology, University of Colorado Denver; University of Minnesota Rochester

**Keywords:** acclimation, altitude, climate change, cold tolerance, dragonfly, melanism, oxygen limitation, reciprocal transplant, UV resistance, wing loading

## Abstract

Climate change is forcing species to move to higher elevations, yet even the most mobile species are struggling to keep pace. However, even if species are capable of dispersing into the mountains, their offspring may not be able to develop the traits needed to tolerate the thin air, intense winds, unpredictable cold snaps and many other challenges that occur at high elevations. Insufficient developmental plasticity could therefore prevent species from establishing in habitats they are otherwise capable of reaching. Here, we tested if low-elevation dragonflies and damselflies possess sufficient developmental plasticity to withstand high-elevation conditions. We reciprocally transplanted early-instar larvae across >1200m of elevation, raised the individuals through metamorphosis, and measured key morphological and physiological traits that are expected to aid life at high elevations. Our results provide evidence that dragonflies and damselflies from low elevations developed greater tolerance of low oxygen when they were raised at high elevations. As hypoxia is one of the major challenges for odonates at high elevation, this phenotypic plasticity should facilitate range shifts. By contrast, there was little-to-no evidence for plasticity in traits related to cold tolerance, UV resistance, or the biomechanics of flight in thin air for either dragonflies or damselflies, and individuals from low-elevation populations often performed worse than their high-elevation counterparts. Overall, these results indicate that low-elevation populations can possess some developmental plasticity that should aid establishment at higher elevations, but it is also clear that plasticity is not a panacea for upslope migration.

## INTRODUCTION

Climate change is pressuring species to move to cooler habitats at higher elevations (Parmesan, 2006; Spence & Tingley, 2020). Although some taxa are tracking their preferred temperatures upslope as predicted (Freeman et al., 2021; McCain & Garfinkel, 2021), even the planet’s most mobile species are trailing behind expectations (Chen et al., 2011; Lenoir et al., 2020; Moore et al., 2023). One impediment to these elevational range shifts could be the wide range of unusual challenges that species face as they disperse higher in the mountains, including cold snaps, severe winds, intense ultraviolet radiation, and thin air (Beniston et al., 1997; Dillon et al., 2006; Spence & Tingley, 2020; Woods et al., 2026). Indeed, species will struggle to establish at higher elevations if the dispersing individuals cannot withstand these harsh conditions or if their offspring cannot develop the tolerances needed to thrive (Comte et al., 2024; Estrada et al., 2016). However, while considerable research has explored if dispersing individuals can tolerate the harsh conditions (Dillon & Frazier, 2006; Joos et al., 1997; Moore et al., 2023, 2026; Spence et al., 2022; Warren & Chick, 2013), far less is known about the extent to which their offspring can develop the traits needed to establish in the mountains (Zettlemoyer & Peterson, 2021).

There are compelling reasons to expect that insufficient developmental plasticity is a major barrier to elevational range shifts. For a species to establish at higher elevations or in any other new environment, the first generations of offspring will usually need to rely on developmental plasticity to thrive before the population can adapt (Merilä & Hendry, 2014; Reed et al., 2011; Sgrò et al., 2016; She et al., 2024; Storz et al., 2010; Usui et al., 2023). However, developmental plasticity is neither universal nor perfect. Some species simply lack the capacity to adjust their development in response to the environment (e.g., van Heerwaarden et al., 2016; Weaving et al., 2022). Other species do exhibit developmental plasticity, but the traits that they can produce are still insufficient to meet the environment’s demands (e.g., Morris, 2014; Swaegers et al., 2020). Because high elevations present species with conditions that they are unlikely to have experienced in their recent evolutionary history (e.g., low oxygen), we should not assume that they possess sufficient developmental plasticity to facilitate an elevational range shift (Martin et al., 2023; Valladares et al., 2014; West-Eberhard, 2003). Thus, even if individuals are robust enough to disperse to higher elevations, their offspring may not be able to develop the traits needed for the population to establish.

To evaluate if elevational range shifts could be limited by insufficient plasticity, we conducted a reciprocal transplant experiment with odonates (Hargreaves et al., 2014). Odonates have long been a model for studying phenotypic plasticity in response to novel developmental conditions (De Block et al., 2008; McCauley et al., 2015; Stoks et al., 2005). However, very few odonate species inhabit high elevations (Moore & Khan, 2023; Wissinger et al., 2016). Recent work has identified some traits that might help this group, including cold tolerance (Bota-Sierra et al., 2022; Moore & Khan, 2023), UV-resistant bodies (Cooper, 2010; Cooper et al., 2016), low wing loading (Moore & Khan, 2023), and tolerance of low oxygen (Moore et al., 2026; Moore et al., in revision). If lowland species do have sufficient plasticity to establish at high elevations, then lowland individuals that develop at high elevations should produce traits that confer similar levels of cold tolerance, UV resistance, and hypoxia tolerance to their highland counterparts (Fig. 1). By contrast, if lowland species do not have sufficient plasticity to facilitate initial establishment at higher elevations, then we should expect lowland individuals to either possess plasticity that does not match the phenotypes expressed by their highland counterparts or possess no plasticity at all (Fig. 1).

**Figure 1.**
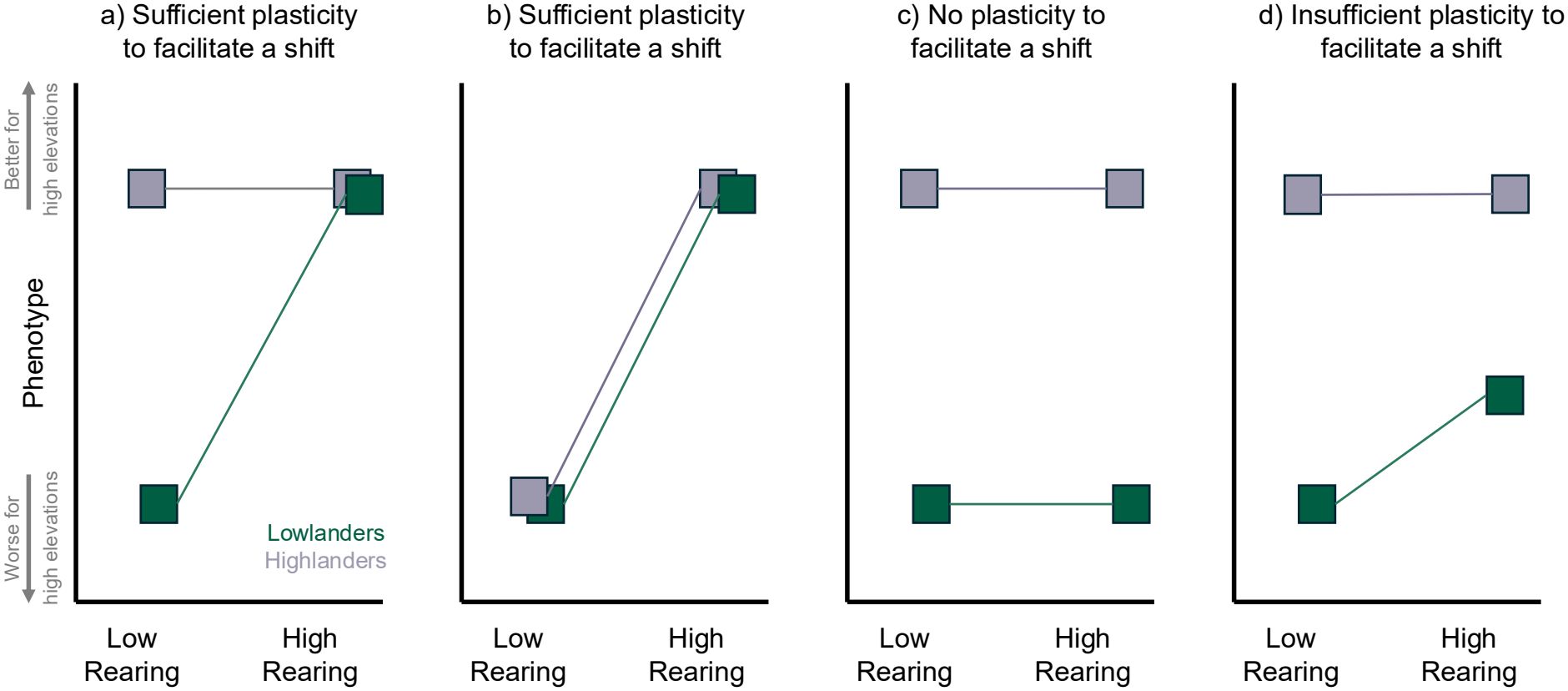
Possible patterns of developmental plasticity that either could (a & b) or could not (c & d) facilitate an elevational range shift.

## METHODS

### Study System

Odonates have established in some of the planet’s most inhospitable habitats, yet they have not found much success colonizing high elevations (Amundrud & Srivastava, 2020; Amundrud et al., 2018; Corbet, 1999). Few species live >3000m above sea level (asl) in North America, and no species are known to consistently live >4000m asl anywhere in the world (Moore & Khan, 2023; Wissinger et al., 2016). Nevertheless, global change is making low elevations less suitable, pressuring many odonates to move to higher elevations (Moore, unpublished). The extent of these range shifts has been inconsistent, however, with some dragonfly species moving >800 m upslope in the Southern Rocky Mountains of Colorado in the last 20 years and other species not shifting at all (Moore, unpublished).

### Experimental Overview

To evaluate how low- vs high-elevation conditions affect the development of the traits needed to establish in the mountains, we conducted a reciprocal transplant experiment (Hargreaves et al., 2014). We first collected early-instar odonate larvae from low-elevation field sites (“lowlanders”) or high-elevation field sites (“highlanders”). We next released half of each group in experimental mesocosm ponds at low elevations and half of each group in mesocosm ponds at high elevations. We allowed the larvae to develop under their experimental conditions through metamorphosis, and then we measured the morphological and physiological traits that they developed as adults. To then determine if lowlanders can develop the traits of highlanders when they experience high-elevation conditions, we specifically compared 1) the traits developed by lowland adults when they were reared in low- versus high-elevation ponds; and 2) the traits developed by lowland adults and highland adults when they were both reared in high-elevation ponds.

### Experimental Set Up

#### Study Sites and Larval Collections

We collected small dragonfly and damselfly larvae (F-3 or earlier) from a low-elevation field site in Denver, Colorado (∼1676m asl) and a high-elevation field site in Buford, Wyoming (∼2502m asl). Using early instar larvae ensured that the individuals would experience their experimental conditions through several more developmental stages before metamorphosis. Lowland dragonfly larvae were collected and added to mesocosms in mid-June. We initially collected and added damselflies as a potential food source in early July, but many individuals ended up emerging, and so we decided to study them as well. Because phenology is delayed at high elevations, highland dragonflies and damselflies were collected in mid-July, roughly 4 weeks after lowland dragonflies and 2 weeks after lowland damselflies. Following a heatwave that killed many lowland dragonflies at the low-elevation rearing site (MRY, personal observation), we replaced any obviously deceased lowland dragonfly larvae in early July (∼60 total larvae).

Following initial collection, we transported larvae to our research lab at the University of Colorado Denver, isolated them in 375 mL opaque plastic cups, and maintained them in a Percival I-36VL Environmental Chamber set to 18°C until processing. In a small number of cases, we ran out of plastic cups and larvae were held in 1940mL plastic containers in groups of <50.

Although we indiscriminately collected larvae that were available in the margins of the ponds at the time of sampling, most experimental individuals came from 3 dragonfly species and 3 damselfly species (Table S1). These dragonfly species were *Libellula luctuosa*, which is never found above 2100m asl; and *Sympetrum pallipes* and *S. internum*, both of which range up above 2500m asl (Prather & Prather, 2014)(Table S1). These species are all in the Libellulidae family. *L. luctuosa* was collected exclusively from our low-elevation site, while the two *Sympetrum* species were collected exclusively from our high-elevation site. The most common damselfly species in the experiment were *Enallagma carunculatum*, *Ischnura damula*, and *Lestes congener* (Table S1). These species are from the Coenagrionidae and Lestidae families (Table S1). All three species can be found at both low and high elevations.

#### Rearing Conditions and Monitoring

Odonates were reared at either Chatfield Farms in Littleton, CO (1676m asl), which was our “low” elevation rearing site, or at the University of Colorado Mountain Research Station (MRS) in Nederland, CO (2919m asl), which was our “high” elevation rearing site. The elevation at MRS is far above the current elevational limit of the dragonfly *L. luctuosa* and near the limits for all of the other species (Prather & Prather, 2014). The elevation of Chatfield Farms is within the historic range of all focal species.

To rear the odonates under their experimental conditions, we set up twenty-four 100L plastic pools in a fashion that mimics the aquatic conditions that odonates encounter while developing. Following standard protocols (e.g., Lis et al., 2020; Moore & Martin, 2018; Moore et al., 2018a, 2018b), these pools were filled with hose water and allowed to dechlorinate for 5 days. We then added an approximately equal amount of detritus and aquatic vegetation to each pool, as well as an upright dowel on which the dragonflies could climb out of the water during emergence. At each rearing site, there were 12 wading pools: 6 pools for lowland larvae and 6 pools for highland larvae. To prevent emerged adults from escaping after metamorphosis, we set up pools within 2.5L x 1.2W x 1.2H m mesh tents. Due to the size and cost of the tents, each tent covered 2 pools that contained larvae from the same elevation of origin (i.e. both pools contained either highlanders or lowlanders). To help foster a prey base for the developing odonates, we collected small aquatic invertebrates (e.g. mosquito larvae, chironomid larvae, zooplankton) from the ponds at Chatfield Farms once a week and added them in approximately equal aliquots to the rearing pools at both elevations.

Following pool setup, larvae were assigned to one of 24 groups, with each group corresponding to one pool to which they would be added (i.e. 2 collection elevations x 2 rearing elevations x 6 groups per rearing elevation). Each group included 25 haphazardly selected dragonfly larvae from a single elevation of origin (not sorted by species), with an approximately even body size distribution between groups, and approximately 15 damselfly larvae. Because we did not initially intend to study damselflies directly, the exact number of damselfly larvae in each group is unknown. However, these densities would be relatively low for both dragonflies and damselflies in the field (Corbet, 1999; Wissinger, 1988), and they are in the range of many prior experiments (e.g., Moore & Martin, 2018; Moore et al., 2018b; Stoks et al., 2005; Van Buskirk, 1988). After group assignment, 6 lowland groups were released into their own pools at the low-elevation rearing site while the other 6 were released into their own pools at the high-elevation rearing site. The same assignment and introduction procedure occurred with the highland groups, where 6 highland groups were released into pools at the low-elevation rearing site and 6 were released into the high-elevation rearing site.

Once larvae were added to rearing pools, we checked them every other day. We recorded instances where adults drowned after emergence or failed to pull themselves free of their exoskeleton and died during metamorphosis. Adults were collected once their wings were fully hardened, which occurred 1-3 days after emergence. At this stage, odonates are strong enough to fly and will not grow further in body length or wing size (Corbet, 1999). Emerged adults were placed into bags and were transported to our lab, where they were transferred to covered dishes and kept in a Percival I-36VL Environmental Chamber set to 18°C overnight. Their morphological and physiological traits were measured the next day.

#### Trait Measurements

We measured 5 traits on each adult: body mass, cold tolerance, oxygen tolerance, wing loading, and body darkness. Body mass, oxygen tolerance, and cold tolerance were all measured on live individuals. After taking these measurements, we sacrificed each adult in a freezer set to −20°C. Then, to measure wing loading and body darkness, we placed each sacrificed adult on a copy stand with a ruler and took a digital image under standard lighting conditions with a Canon Rebel^®^ digital camera from above.

#### Body mass

We first measured the mass of each adult to the nearest thousandth of a gram. This measurement enabled us to calculate wing loading (see below), and it also allowed us to evaluate if the nutritional conditions differed between the low-elevation and high-elevation rearing sites. However, a supplemental analysis showed no differences in body mass for either dragonflies or damselflies (Table S2), indicating the nutritional environments were similar between the rearing sites. One damselfly had a recorded body mass that was more than an order of magnitude larger than any other individual despite having one of the smallest wing areas. We therefore removed this outlier from all analyses.

### Cold tolerance

To evaluate each adult’s ability to tolerate the cold snaps that frequently occur at high elevations, we measured its “chill coma recovery” time. Here, we placed each adult in its covered dish into a 0°C environmental chamber for one hour. This induced a chill coma. Then, we immediately returned the individuals to an 18°C environmental chamber and filmed the adults waking up over the next 75 minutes with a GoPro HERO 11^(R)^. Using these videos, adults were first categorized based on whether they woke up during this period (yes/no). However, only 3.9% of adults did not wake up, so we subsequently removed these individuals from the analysis. For adults that successfully regained consciousness during the 75 minutes, we recorded its chill coma recovery time as the time it took (seconds) for an individual’s first sign of movement.

### Tolerance of low oxygen

To assess each adult’s tolerance of low oxygen, we measured its flight endurance under the low-oxygen conditions that are found around the highest-documented dragonfly occurrence in Colorado (4170m asl, P_O2_=∼95mmHg). The day after an adult was collected, it was placed in a DigiTherm^®^ incubator set to 31°C for at least 20 minutes to reach a near optimal body temperature for flight performance (Moore et al., 2019). Then, each individual was put in a vinyl-sided tent (102 x 66 x 61cm) attached to a Hypoxico^®^ Sierra 100 Altitude Generator. This device pumps air into a closed space, filtering out O_2_ while keeping total air pressure nearly constant, thereby allowing us to manipulate O_2_ without dramatically changing air density. After releasing the adult into the flight chamber, we then encouraged it to take flight and remain aloft during a three-minute trial. Any time the adult landed, we immediately shook the tent to compel take-off. Each adult’s total time in flight (seconds) during this trial was scored as its flight endurance under low oxygen. Because insect flight is completely aerobic (Harrison et al., 2018a), forcing adults to fly until exhaustion is a procedure that is commonly used to measure the aerobic performance of dragonflies (Harrison & Lighton, 1998; Henry & Harrison, 2014).

#### Wing loading

To measure each adult’s biomechanical ability to generate lift in the thin air that occurs at high elevation, we calculated its “wing loading” (Moore & Khan, 2023; Yang et al., 2025). Here, we calculated the ratio of each adult’s body mass to its wing surface area. With the pictures of each adult, we used ImageJ to measure the surface area (mm^2^) of the fore- and rearwing on one side of the body. We then calculated wing loading by dividing each adult’s body mass by the surface area of its wings.

#### Body darkness

To measure each adult’s ability to simultaneously absorb additional solar radiation for heating (Moore et al., 2019; Novella-Fernandez et al., 2023) and defend against ultraviolet radiation with melanin in its exoskeleton (Cooper, 2010), we measured the darkness of its body. Here, we used ImageJ to measure the darkness of 5 haphazardly chosen points along an individual’s body. For each point, we calculated the gray value for each selected pixel (0=pure black, 255=pure white). Each individual’s body darkness was then considered the average of the 5 values. To control for slight differences in lighting from one image to the next, we also took the average grey score of the standard white background immediately next to the individual. We calculated body darkness by subtracting the mean gray value of the individual from the mean gray value of the standard. In this metric, larger numbers correspond to darker individuals (see also Moore et al., 2018a).

### Statistical Analyses

All analyses were conducted in R version 4.6.0 (R Core Team, 2026). We compared support among our 5 *a priori* biological hypotheses using an AIC_c_ model comparison approach (Table 1). To first model the hypothesis that plasticity alone is responsible for traits developed at high elevations (Fig. 1b), we fit a model with rearing site as the only predictor. To model the hypothesis that lowlanders do not have plasticity and perform consistently worse than highlanders regardless of where they develop (Fig. 1c), we fit a model with elevation of origin as the only predictor. To model the hypothesis that lowland individuals possess plasticity but highlanders still perform consistently better regardless of developmental location, we fit a model with both rearing site and elevation of origin as predictors. To model the hypothesis that only lowlanders have plasticity and it is sufficient to develop the traits produced by highlanders (Fig. 1a), we fit a model with rearing site, elevation of origin, and their interaction as predictors. Finally, to model the possibility that traits are neither plastic nor consistently different between populations, we fit an intercept-only model. We used the R package ‘AICcmodavg’ to compare support among these 5 models and to estimate Akaike model weights and evidence ratios (Mazerolle, 2023). To ensure that parameter estimates from the top models were in the predicted directions for each hypothesis, we estimate and report the contrasts ± SE from our best-supported models, and we evaluate uncertainty in their model-estimated effects using 95% and 90% confidence intervals.

**Table 1.** Model structure, Akaike weights, and evidence ratios for each of our 5 *a priori* biological hypotheses. Values for each trait by suborder combination are Akaike weights shown on top, and evidence ratios are shown in parentheses on bottom. Evidence ratios for each model are reported as the numbers of times that the top model is better than each focal model. The top model is shown with an asterisk.

| **Biological Hypothesis** | **Model** | **Chill Coma Recovery Time** |  | **Flight Endurance under Low O<sub>2</sub>** |  | **Wing Loading** |  | **Body Darkness** |  |
|  |  | **Dragonfly** | **Damselfly** | **Dragonfly** | **Damselfly** | **Dragonfly** | **Damselfly** | **Dragonfly** | **Damselfly** |
|---|---|---|---|---|---|---|---|---|---|
| **Plasticity in response to developing at high elevation** | **~ Rearing site** | 0.01<br>(40.0) | 0.29<br>(*) | 0.07<br>(4.4) | 0.37<br>(*) | 0.21<br>(2.5) | 0.05<br>(12.8) | 0.08<br>(6.1) | 0.01<br>(50.9) |
| **Consistent difference between highlanders and lowlanders** | **~ Elevation of origin** | 0.27<br>(1.7) | 0.18<br>(1.6) | 0.30<br>(1.1) | 0.10<br>(3.6) | 0.18<br>(2.9) | 0.58<br>(*) | 0.48<br>(*) | 0.40<br>(1.1) |
| **Plasticity and Consistent Differences** | **~ Rearing + Elevation of origin** | 0.45<br>(*) | 0.12<br>(2.4) | 0.18<br>(1.8) | 0.13<br>(2.9) | 0.07<br>(7.7) | 0.25<br>(2.4) | 0.15<br>(3.2) | 0.43<br>(*) |
| **Lowlanders have plasticity that allows them to produce traits of highlanders** | **~ Rearing x Elevation of Origin** | 0.26<br>(1.8) | 0.12<br>(2.4) | 0.32<br>(*) | 0.13<br>(2.7) | 0.02<br>(22.2) | 0.09<br>(6.5) | 0.04<br>(10.8) | 0.14<br>(3.0) |
| **No plasticity nor consistent differences** | **~ 1** | 0.01<br>(31.5) | 0.29<br>(*) | 0.12<br>(2.7) | 0.27<br>(1.4) | 0.52<br>(*) | 0.04<br>(14.5) | 0.24<br>(2.0) | 0.02<br>(18.2) |

We began by comparing variation in emergence. Because we did not know the precise number of damselflies that went into the experiment, we focused on two measures of emergence only in the dragonflies. First, we compared the total number of individuals who attempted to emerge, regardless of whether or not their metamorphosis was successful. Here, we used the proportion of individuals from each block that attempted to emerge out of the 50 that were released into the two pools within the block. Despite being a proportion variable, the variable was nearly normally distributed, and we therefore fit linear models when comparing differences among treatments. Second, we also compared the proportion of emergers that died while attempting to pull themselves free from their exoskeletons. Here, we fit binomially distributed generalized linear models using the events/trials syntax (Warton & Hui, 2011), with each block’s number of failed emergences and number of successful emergences as the two-column response variable. If lowland dragonflies have plasticity in emergence success that allows them to perform as well as highlanders, then the best-supported model should either be the rearing site model or the interaction model, and contrasts should show that individuals that develop at high elevation should have similar emergence success regardless of their elevation of origin.

We next evaluated support for our 5 hypotheses for the four adult phenotypes that are related to high-elevation life in odonates: chill coma recovery, oxygen tolerance, wing loading, and body darkness (Table 1). In each case, we fit mixed-effects models using the ‘lme4’ package (Bates et al., 2015). To improve normality of the model residuals, we ln-transformed all traits. In addition to the fixed effects defined by our biological hypotheses (Table 1), each model also initially included both Species and Block as random effects. However, Block never improved any model, and we therefore did not include it when fitting and comparing among our candidate models (Table S3). If lowlanders have sufficient plasticity to produce the focal traits of highlanders and, therefore, to facilitate an elevational shift, then the best-supported model should either be the model that includes only rearing site or the model that includes the interaction between rearing site and elevation of origin (Table 1). Moreover, the contrasts should show that lowlanders that develop at high elevations have similar trait values to highlanders and also have improved performance over those that develop at low elevations (Fig. 1a,b).

## RESULTS

### Dragonfly Emergence Success

There were no obvious differences in total attempted emergences among our treatments (Fig. 2a). The best model included only the intercept (w=0.71), and it was >4.4x more likely than any other model.

**Figure 2.**
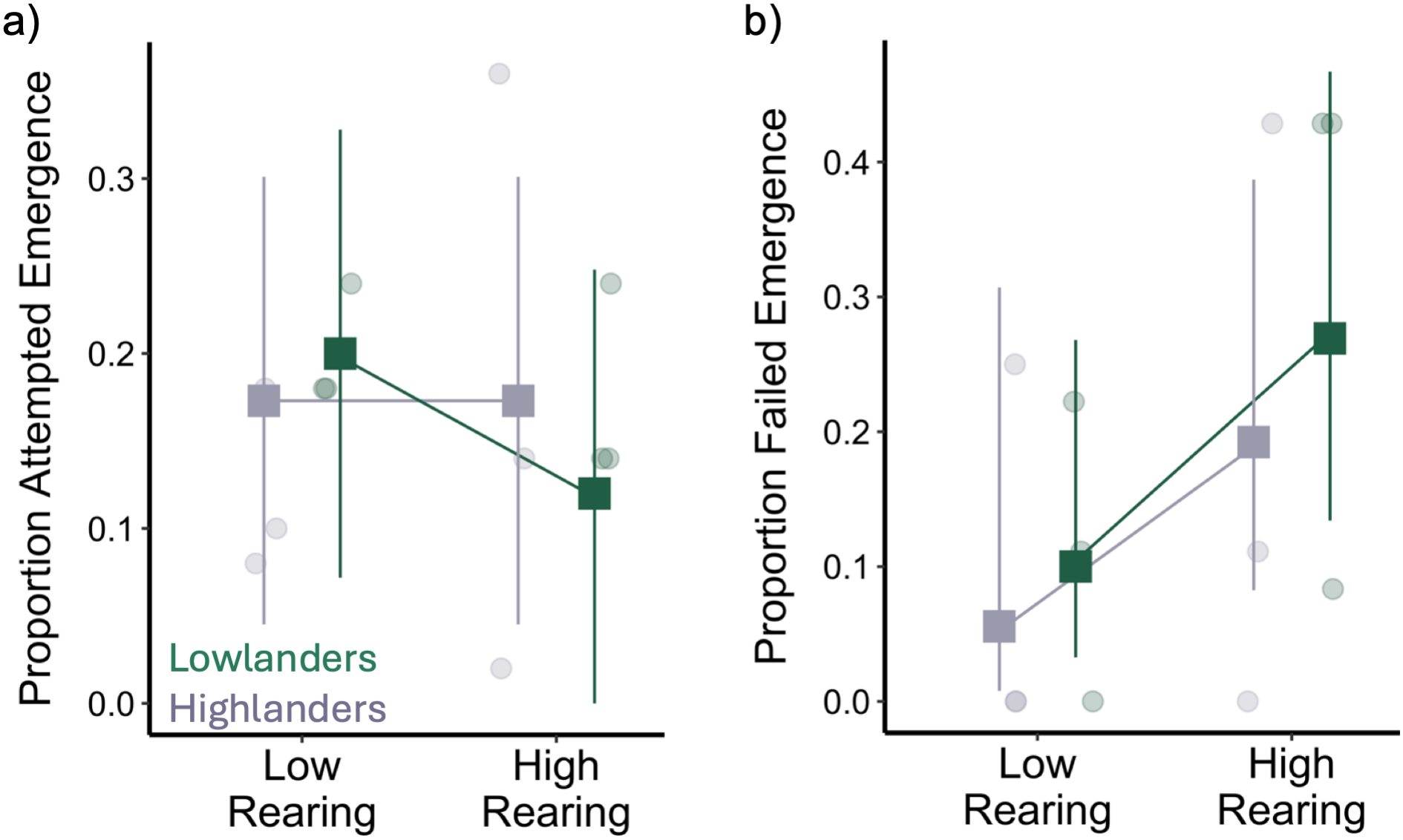
Patterns of emergence among dragonflies. Each point is a replicate block consisting of individuals from two pools. The squares are the estimated marginal means ± the 95% confidence intervals. Panel A shows the proportion of all individuals that attempted emergence, regardless of whether or not it was successful. Panel B shows the proportion of individuals that attempted emergence but got stuck in their exoskeletons and died.

By contrast, the best-supported hypothesis for emergence failure was one in which the probability differed between high-elevation and low-elevation rearing sites (w=0.52). However, the model showed that dragonflies that developed at high elevation were 2.8x more likely to die during emergence than those that developed at low elevation (1.19±0.62, 95%CIs: 0.052 to 2.53; Fig. 2b). This best-supported model of emergence failure received 1.9x more support than the next best model, which only included the intercept (w=0.27).

### Chill Coma Recovery Time

The two best-supported hypotheses for dragonfly chill coma recovery time both showed that highland dragonflies recovered marginally faster than lowland dragonflies (−1.360±0.317, 90%CIs: −2.340 to −0.378; Fig. 3a). Opposite to our prediction, however, the best-supported hypothesis (w=0.45) also suggested that dragonflies reared at low elevations recovered marginally sooner than those reared at high elevations (−0.447±0.241, 90%CIs: −0.854 to −0.041). However, this model only received modestly more support than one that included just elevation of origin (w=0.27, evidence ratio=1.7; Table 1).

**Figure 3.**
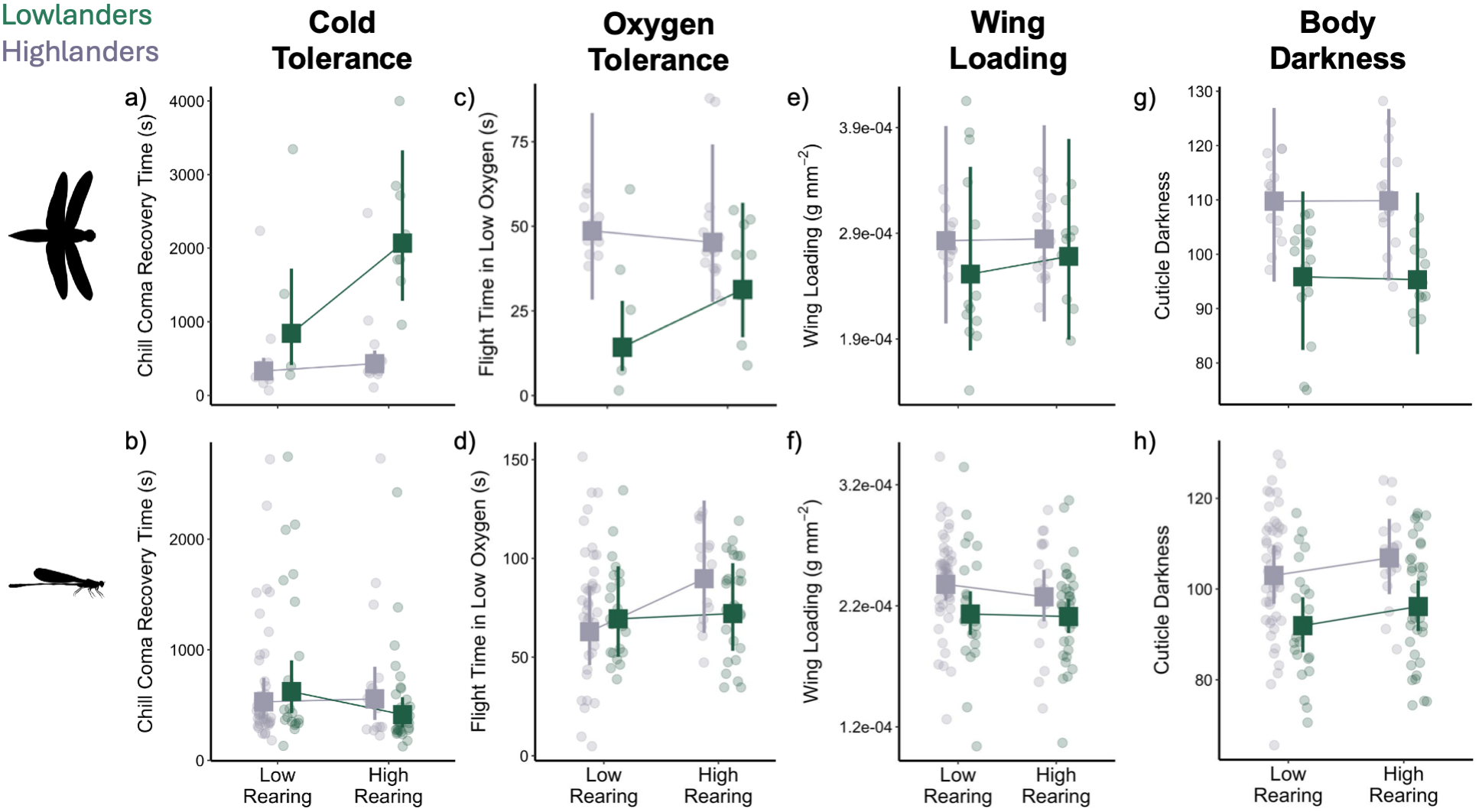
Responses of dragonflies (top row) and damselflies (bottom row) to developing at high vs low elevations. Each point is the partial residual value for an individual from the full model with the interaction, and the squares are the estimated marginal means ± 95% confidence intervals from that full model.

For damselflies, two hypotheses about chill coma recovery time received identical support (evidence ratio=1.0; Table 1), but neither model provided strong evidence for plasticity or consistent differences between populations. The first model included rearing site (w=0.29), but it showed no significant difference between the groups (−0.199±0.137; 90%CIs: −0.426 to 0.028; Fig. 3b). The second model included only the intercept (w=0.29).

### Flight Endurance Under Low Oxygen

There was about equal support for the hypotheses that 1) lowlanders had sufficient plasticity in flight endurance (w=0.32) and 2) highlanders were consistently better than lowlanders (w=0.30; Table 1). In the best-supported model (evidence ratio=1.1), which included the interaction, lowlanders reared at high elevation flew >2x longer than lowlanders reared at low elevation (0.786±0.340, 95% CI: 0.097 to 1.476; Fig. 3c). Moreover, this model estimated that lowlanders flew for only one-third as long as highlanders when both developed at low elevation (−1.226±0.478, 95% CI: −2.250 to −0.201), but they had similar endurance when they both developed at high elevation (0.367±0.453, 95% CI: −0.697 to 1.430). The second best-supported model included only elevation of origin (evidence ratio=1.1, Table 1), though the highlanders’ endurance advantage was not significant in this model (0.737±0.435, 90% CI: −0.11 to 1.58).

For damselflies, there was similar support for the hypotheses that 1) there is plasticity in flight endurance for both lowlanders and highlanders (w=0.37); and 2) there are neither plastic nor population-level differences (w=0.27, evidence ratio=1.4; Table 1). The best-supported model of damselfly flight endurance under low O_2_ estimated that individuals that developed at high elevation flew marginally longer than those that developed at low elevation (0.181±0.105, 90%CIs: 0.006 to 0.356; Fig. 3d).

### Wing Loading

The best-supported hypothesis of dragonfly wing loading was that there is neither plasticity nor consistent differences between highlanders and lowlanders (w=0.52; Fig. 3e). This intercept-only model was >2.5x more likely than any other model (Table 1).

The best-supported hypothesis for damselfly wing loading was that there were consistent differences between highlanders and lowlanders (w=0.58), but the difference was in the opposite direction to the prediction and also not significant (0.103±0.066, 95%CIs: −0.060 to 0.265; Fig. 3f). This model received 2.4x more support than any other model (Table 1).

### Body Darkness

The best-supported hypothesis for dragonfly body darkness indicated that highlanders were marginally darker than lowlanders (0.140±0.080, 90%CIs: 0.003 to 0.271; w=0.48; Fig. 3g). However, this hypothesis received only somewhat more support than the hypothesis that there is neither plasticity nor consistent differences between the populations (w=0.24, evidence ratio=2.0; Table 1).

The two best-supported hypotheses for damselfly body darkness both indicated that highlanders were ∼10% darker than lowlanders (0.102±0.034, 95%CIs: 0.035 to 0.170; Fig. 3h). The best-supported hypothesis also suggested both highlanders and lowlanders exhibit some plasticity (w=0.43), but the model estimated only a non-significant trend of darker bodies for those damselflies that developed at high elevation (0.038±0.027, 90%CIs:-0.007 to 0.082). The second best-supported hypothesis was about equally likely (w=0.40, evidence ratio=1.1; Table 1), and it included only the effect of elevation of origin.

## DISCUSSION

In order to disperse to cooler habitats at higher elevations, species will need to overcome the unusual suite of challenges that occur in those habitats (Spence & Tingley, 2020). Here, we conducted a reciprocal transplant experiment with odonates to assess if species possess developmental plasticity that could allow them to overcome those challenges. Our results provide some evidence that they do. Lowland dragonflies and damselflies that developed at high elevation were more capable of performing under lower oxygen than those that developed at low elevations.

As low oxygen is one of the biggest problems for odonates at high elevations (Moore & Khan, 2023; Moore et al., 2026; Moore et al., in revision), our results indicate that lowland populations of both suborders exhibit plasticity that should help them establish as they move to high elevations. However, there was only marginal evidence for plasticity in the other traits that are thought to facilitate high-elevation life. Overall, our results indicate that odonates have at least some plasticity that will help them establish at high elevations but, also, that plasticity is unlikely to be a panacea for elevational range shifts.

Our findings offer evidence that lowland odonates likely possess some plasticity that could help dispersing populations overcome one of the major challenges they face at high elevations: low oxygen. Individuals from both suborders performed somewhat better under low oxygen when they developed in the high-elevation habitat (Fig. 3c,d). However, the modifications that underpin this plasticity remain to be discovered. Anatomical changes are one possibility. For example, drosophilids that develop under low oxygen produce wider tracheoles and more mitochondria in metabolically active tissues (Centanin et al., 2010; Harrison et al., 2018b; VandenBrooks et al., 2018). Such changes should help with oxygen delivery and use; and, indeed, dragonflies that were collected from high elevation in another study also had wider tracheoles into their flight muscles than did their low-elevation counterparts (Moore et al., in revision). Although the role of plasticity in generating such patterns remains to be tested directly, our results suggest that the elevational range shifts of lowland odonates are unlikely to be stymied by insufficient plasticity to withstand the low oxygen. In the case of dragonflies, our study also offers evidence that highlanders do not possess plasticity in response to low oxygen and, instead, consistently perform well under low oxygen conditions regardless of where they develop (Fig. 3c). Importantly, the species that we used from high elevations also occupy low elevations in other parts of their range (Prather & Prather, 2014), suggesting that any traits that these individuals possessed could be due to adaptation following a colonization of high elevations. While our design prevents us from concluding with certainty that high-elevation populations of dragonflies have become canalized against low oxygen, our results are consistent with such an outcome (Ghalambor et al., 2007; West-Eberhard, 2003). With even closely related odonates exhibiting quite different elevational maxima (Prather & Prather, 2014), our findings imply that odonates might be well suited to future studies of the evolution of phenotypic plasticity across elevational gradients.

We found only minimal evidence that lowland odonates possess plasticity in other putatively important traits. When lowland odonates developed at high elevations, only the damselflies provided any evidence at all of the predicted responses, exhibiting non-significantly lower wing loading, darker bodies, and faster recovery from chill coma. Thus, while dragonflies and damselflies appear to have some plasticity to overcome low oxygen, most odonates may still struggle to develop traits that allow them to overcome the other challenges at high elevation (Bota-Sierra et al., 2022; Moore et al., 2023). This finding emphasizes that plasticity is not an all-or-none phenomenon: species may have sufficient plasticity for some traits (e.g., oxygen tolerance), but weak or no plasticity for others. Nevertheless, it remains to be seen if dispersal is truly impeded by the apparent lack of plasticity for other traits. For example, as temperatures rise in the mountains, the cold should become less of an issue for populations moving to higher elevations (Spence & Tingley, 2020). Moreover, damselflies and especially dragonflies are quite adept thermoregulators that have a number of behavioral and morphological advantages that allow them to manage fluctuations in temperature (May, 1976; Moore et al., 2024). By contrast, odonates have some of the highest oxygen demands of any terrestrial animal (Corbet, 1999; Henry & Harrison, 2014), which should make low oxygen at high elevations just as challenging in the warmer climates of the future—or perhaps even more so (Jacobsen, 2020; Woods et al., 2026). It is therefore possible that the minimal plasticity in these other traits is not a major issue for odonates moving to higher elevations, though direct tests remain necessary.

If lowland adults possess developmental plasticity in key traits that should help them succeed at high elevations, it remains to be seen what forces prevent species from moving to higher elevations (Comte et al., 2024; Estrada et al., 2016). Two components of the process seem plausible. First, our experiment showed that individuals that developed at high elevations were more likely to die during emergence than those that developed at low elevations. Thus, even if the larvae can grow and survive perfectly well and the adults mostly possess the traits they need, it is possible that individuals are much more likely to die when they attempt the transition between stages (Jakob & Suhling, 1999). While our results indicated that both lowland and highland dragonflies struggled to emerge at high elevations (Fig. 2b), equal levels of emergence failure might be a bigger challenge for range-shifting animals because their population sizes will be smaller and less robust to elevated mortality (Martin et al., 2023; Willi et al., 2006). A second possibility is that adults that developed at low elevations may struggle to actually disperse to and breed at higher elevations in the first place (Moore et al., 2023; Spence et al., 2022). Among odonates and many other animals, it is newly mature adults that actually disperse (Benard & McCauley, 2008), and these individuals will have developed at a lower elevation. Our results show that lowland individuals that developed at low elevations performed worse under low oxygen than those that developed at high elevations. Likewise, other work in dragonflies shows that even fully mature adults from low elevations struggle to fly under the low oxygen that is found at high elevations (Harrison & Lighton, 1998; Moore et al., in revision). Thus, elevational range shifts might be hindered by insufficient tolerance of the actual dispersers rather than the first generation to grow up there.

In addition to providing modest evidence for plasticity among the lowlanders, our results revealed that highlanders often constitutively possess the traits that are thought to aid high-elevation life. These findings could reflect differences between populations that have adapted to high vs low elevations (Ghalambor et al., 2007; West-Eberhard, 2003) or between species that do or do not possess pre-existing adaptations to allow them to inhabit high elevations (Khaliq et al., 2023; Moore & Cushing, 2026). While the pattern is intriguing, caution is warranted when interpreting the results. For example, we collected individuals from just a single high-elevation site. It is therefore plausible that this site is not representative—though it is notable that differences were almost always in the predicted direction (Fig. 3). Additionally, because individuals had already gone through a few larval instars before collection, it is plausible that the phenotypes of the highlanders are due to plasticity that was induced even earlier than we collected them. While we cannot rule out this possibility, prior work has shown that physiological characteristics, like oxygen tolerance, can shift quickly from one larval instar to the next depending on the environmental conditions (Harrison et al., 2018a). These findings suggest that any impacts of earlier conditions should have been erased by our experimental treatment. Likewise, similar developmental studies in odonates indicate that the production of adult morphology occurs primarily during the final larval instars (Moore & Martin, 2018; Stoks & Córdoba-Aguilar, 2012), which are the stages that we manipulated and studied here. Thus, while we must be careful not to overinterpret the differences between the highlanders and lowlanders, there is some reason to think that high-elevation odonates may have inherent advantages to living in those harsh environments.

All over the world, climate change is pressuring species to move higher into the mountains (Parmesan, 2006). Nevertheless, few species are moving as high or as fast as expected (Chen et al., 2011; Lawlor et al., 2024; Lenoir et al., 2020). Our findings in odonates suggest that this mismatch is unlikely to be explained solely by insufficient plasticity in response to the unusual challenges that species face once they reach the novel environments. To be sure, it remains to be seen how generalizable these results are. However, the literature is rife with examples of developmental plasticity in response to environmental stressors like hypoxia and hypothermia (West-Eberhard, 2003). Thus, while other barriers to elevational range shifts clearly exist, our results support the hypothesis that species might have the capacity to establish in those harsh, montane habitats if they can arrive.

## ACKNOWLEDGEMENTS

J Loeffler, M-L Le, K Alvarez, T Steinmeier, L Goldpenny, and S Nalley for help with data collection. M Wunder helped with statistical analysis. G Ragland, R Hufft, H Schroeder, J Stroud, A Lenard, A Brasket, M Evans, M Mokriski, G Moore, and S Nalley offered feedback that improved the project and manuscript. MPM was funded by NSF Award IOS-2532582.

## DATA AVAILABILITY

All data and code underlying our analyses are available to the editors and referees during review at our lab’s GitHub (https://github.com/moore-EEW-lab/2025-reciprocal-transplant-experiment/releases/tag/v.1). After acceptance, all data and code will be permanently archived on Zenodo.

## AI STATEMENT

The authors used ChatGPT to help with copyediting, improving readability, and formatting the reference list. The authors reviewed and edited all text, verified all citations, and take responsibility for the final content.

## Notes

https://github.com/moore-EEW-lab/2025-reciprocal-transplant-experiment/releases/tag/v.1

### Competing Interest Statement

The authors have declared no competing interest.

