## Supplemental Tables for "The mountains are calling, can I go? Developmental plasticity may alleviate hypoxia during the elevational range shifts of lowland odonates"

### SUPPORTING MATERIALS

**Table S1.** Species used in the reciprocal transplant experiment. Dragonfly species were either collected from a high or low elevation, while some damselfly species were collected from both elevation sites. While the number of larvae from each species put in each treatment is unknown, the number of odonates that attempted to emerge is reported below, separated by species and elevation of origin. Elevation limit data from Prather and Prather (2014).

| Species | Suborder | Elevation Limit | Collection Elevation(s) | # Emergence Attempts |
| --- | --- | --- | --- | --- |
| *Libellula luctuosa* | Dragonfly | 2100m | Lowland | 54 |
| *Plathemis lydia* | Dragonfly | 1800m | Lowland | 1 |
| *Erythemis simplicicollis* | Dragonfly | 1600m | Lowland | 2 |
| *Erythemis collocata* | Dragonfly | 1600m | Lowland | 1 |
| *Sympetrum pallipes* | Dragonfly | 2500m | Highland | 23 |
| *Sympetrum internum* | Dragonfly | 3100m | Highland | 19 |
| *Libellula quadrimaculata* | Dragonfly | 3000m | Highland | 2 |
| *Leucorrhinia intacta* | Dragonfly | 2500m | Highland | 1 |
| *Enallagma carunculatum* | Damselfly | 2400m | Lowland | 2 |
| | | | Highland | 29 |
| *Ischnura damula* | Damselfly | 3100m | Lowland | 20 |
| | | | Highland | 60 |
| *Lestes congener* | Damselfly | 3000m | Lowland | 4 |
| | | | Highland | 2 |
| *Lestes disjunctus* | Damselfly | 1800m | Lowland | 1 |
| *Enallagma civile* | Damselfly | 3600m | Lowland | 5 |

**Table S2.** Model structure, Akaike weights, and evidence ratios for the 5 a priori biological hypotheses explaining variation in body mass. Values are Akaike weights for each candidate model, with evidence ratios shown below in parentheses. Evidence ratios are reported as the number of times better the best model is better supported than the focal model. Because the model including only rearing site never received much support, there is little evidence for nutritional differences between the high and low elevation rearing sites.

| Biological Hypothesis | Model | Dragonflies | Damselflies |
| --- | --- | --- | --- |
| **Plasticity in response to developing at high elevation** | **~ Rearing site** | 0.21<br>(2.3) | 0.13<br>(3.3) |
| **Consistent difference between highlanders and lowlanders** | **~ Elevation of origin** | 0.19<br>(2.5) | 0.43<br>(*) |
| **Plasticity + Consistent Differences** | **~ Rearing + Elevation of origin** | 0.08<br>(6.5) | 0.23<br>(1.9) |
| **Lowlanders have plasticity that allows them to produce traits of highlanders** | **~ Rearing x Elevation of Origin** | 0.02<br>(22.3) | 0.12<br>(3.5) |
| **No plasticity nor consistent differences** | **~ 1** | 0.49<br>(*) | 0.09<br>(4.7) |

**Table S3.** Akaike weights and evidence ratios comparing models with vs without the blocking factor as a random intercept in the model with both fixed effects and their interaction. Values are Akaike weights for each candidate model, with evidence ratios shown below in parentheses. Evidence ratios are reported as the number of times better the best model is better supported than the focal model. Because the models including only block never received much support, we do not consider them further.

| **Adult trait** | **Dragonflies** | | **Damselflies** | |
| --- | --- | --- | --- | --- |
| | **With block** | **Without block** | **With block** | **Without block** |
| **Chill coma recovery** | 0.33<br>(2.0) | 0.67<br>(*) | 0.24<br>(3.2) | 0.76<br>(*) |
| **Flight endurance under low O2** | 0.19<br>(4.3) | 0.81<br>(*) | 0.24<br>(3.2) | 0.76<br>(*) |
| **Wing loading** | 0.22<br>(3.5) | 0.78<br>(*) | 0.29<br>(2.4) | 0.71<br>(*) |
| **Body darkness** | 0.22<br>(3.5) | 0.78<br>(*) | 0.25<br>(3.0) | 0.75<br>(*) |
